# A Platform for Studying RNA Interactions with RIG-I and TLR3 Reveals Distinct and Overlapping Signaling Networks

**DOI:** 10.64898/2026.12.16.774625

**Authors:** Benjamin J Cryer, William J Schulze, Makenzie A Bartlett, Erin E Wieland, Addison N Sextonson, Margaret J Lange

## Abstract

**Background:** RNA is now routinely used to improve human health. However, the molecular mechanisms that govern how sequence and secondary and tertiary structures modulate signaling from distinct pattern-recognition receptors (PRRs) are still relatively understudied. For dsRNA-sensing PRRs, this is partly because the synthetic double-stranded RNA poly(I:C), the most commonly used agonist for these proteins, is recognized by multiple PRRs and does not reflect the sequence heterogeneity and structural complexity of native viral transcripts. Here, we engineered a system to enable the study of RNA-PRR interactions and their downstream signaling outcomes.

**Methods:** To facilitate the study of how modular RNA shapes the transcriptional outcomes of the RNA sensors TLR3 and RIG-I, we developed a knockout reporter system in the human cell line HEK293FT. Beginning with cells stably engineered to express an NFκB-driven eGFP reporter, we used CRISPR/Cas9 to generate TLR3, RIG-I, and TLR3/RIG-I double knockout lines in parallel. These cells were then challenged with RNA and the change in eGFP expression was measured by flow cytometry. Short-read RNA sequencing was used to compare the gene expression patterns between each knockout.

**Results:** We demonstrate several proof-of-concept uses for this system, including validation of PRR-specific NFκB-mediated pro-inflammatory responses to both poly(I:C) and virus-derived ssRNA, functional reintroduction of wildtype or mutant TLR3, and pulldown of TLR3-associated RNAs. Through analysis of the RNA transcriptomes of each cell line, we further describe the differential expression of transcripts across key signaling pathways (PI3K-Akt, MAPK, cytokine signaling) in the absence of ligand recognition, establishing the baseline contributions of each PRR to cellular homeostasis against which future ligand-specific comparisons can be interpreted.

**Conclusions:** Both TLR3 and RIG-I can drive NF-κB signaling in response to structured ssRNA, not just dsRNA. Despite often being described as having similar signaling networks, TLR3 and RIG-I knockout both uniquely regulated several different cellular pathways. This cellular system will be useful for the study of PRR-RNA interactions and the impact on signaling of differential ligand recognition.

## Introduction

Nucleic acids are a critical recognition signature for the mammalian immune system, as evidenced by a wide and overlapping repertoire of nucleic–acid-sensing Pattern Recognition Receptors (PRRs)[1]. The activation of nucleic acid sensing PRRs launches signaling cascades that promote inflammation, pathogen clearance, wound healing, and an eventual return to homeostasis. Pathogen- or damage-associated nucleic acid signatures are often differentiated from benign host species by relatively subtle, but key, differences, such as abnormal intracellular localization or distinct chemical modifications. Knowledge of the precise recognition requirements for nucleic acid-sensing PRRs therefore holds great therapeutic potential; nucleic acid therapeutics intentionally designed to antagonize or agonize specific PRRs can avoid unwanted inflammation or be finely tuned to elicit precise, programmable, and potentially personalized responses from the immune system [2]. To this end, further study of RNA sensors and the fundamental principles underlying molecular recognition of RNA is warranted.

Toll-Like Receptor 3 (TLR3) and Retinoic-acid Induced Gene I (RIG-I) are two critical RNA sensing PRRs, similar in several respects. Both PRRs canonically respond to double-stranded RNA (dsRNA) present during viral infection, resulting in signaling cascades that activate transcription factors such as Activator Protein 1 (AP-1), Interferon Regulatory Factor 3 (IRF3), and Nuclear Factor kappa B (NF-κB), leading to anti-microbial responses. Additionally, TLR3 and RIG-I both have prospective roles in anti-tumor immunotherapy through promotion of tumor cell death and activation of both innate immune and adaptive immune effector cells[3–6].

However, the recognition requirements and functions of these PRRs have primarily been studied using poly(I:C), a synthetic dsRNA, leaving the precise mapping of the unique responses of these PRRs to natural RNAs relatively unexplored. While poly(I:C) has been a useful tool for this purpose due to its stability and robust activation of both PRRs, it has several drawbacks. It is produced as a heterogeneous mixture consisting of duplexes of multiple lengths, which makes its toxicity difficult to control and limits its utility as a therapeutic. Its synthetic nature also fails to reflect the sequence heterogeneity and structural complexity of native viral transcripts. Furthermore, as poly(I:C) is recognized by both RIG-I and TLR3, it can be challenging to differentiate the overlapping functions of these receptors, particularly on an organism scale.

Many viruses utilize structured nucleic acid elements, typically in RNA, for critical replication processes including regulating translation, packaging genomes, evading the immune system, and recruiting host elements[7]. Indeed, these structured elements can be conserved even when sequence is not[8], marking these structures as potentially recognizable patterns. Both RIG-I and TLR3 have been reported to sense specific structured single-stranded RNA (ssRNA)[9]; however, the sequence and structure space within natural RNA that is capable of interacting with these two PRRs is still being explored. While several examples of specific RNA ligands have been reported, a systematic examination of reproducible interacting motifs is still needed. Such an examination requires a system in which the contributions of each PRR can be resolved independently against a defined cellular background.

Here, we establish a cellular platform for the study of RIG-I and TLR3 mediated RNA-immunogenicity. Beginning with HEK293FT cells engineered with a stable NFκB-driven enhanced green fluorescent protein (eGFP) reporter, we utilized CRISPR/Cas9 to develop TLR3, RIG-I, and TLR3/RIG-I double knockout (KO) cell lines in parallel. We validate the NFκB-mediated pro-inflammatory response of these cells with both poly(I:C) and virus-derived RNA and demonstrate that this platform is suitable for RNA-protein interaction studies by pulling down viral RNA associated with FLAG-tagged TLR3. Lastly, because the interpretation of any ligand-stimulated response depends on knowledge of the behavior of each individual KO cell line, we describe the observed changes in gene expression between the KO cells across key signaling pathways in the absence of ligand recognition. These changes highlight the differences and overlap of these PRR signaling networks, demonstrate the unique contributions of each PRR to cellular homeostasis, and establish the baseline against which future ligand-specific comparisons can be interpreted.

## Materials and Methods

### Plasmids and Reagents

The empty vector plasmid, pcDNA3.1, and the vesicular stomatitis virus glycoprotein (VSV-G) expression plasmid, pMD2.G, were obtained from Invitrogen. Wildtype MLV Gag has been previously described[10] and was a gift from Dr. Walther Mothes. The following plasmids were obtained from Addgene: pSIRV-NF-kB-eGFP (Addgene #118093, a gift from Dr. Peter SteinBerger), LentiCRISPRv2 (Addgene #52961, a gift from Dr. Feng Zhang), psPAX2 (Addgene #12260, a gift from Dr. Didier Trono), hTLR3-pcDNA3, denoted FLAG-TLR3 in the text (Addgene # 32712, a gift from Saumen Sarkar). FLAG-RIG-I was generated by replacing the *TLR3* ORF from hTLR3-pcDNA3 with the *RIGI* ORF from pUNO1-hRIGI (Invitrogen). The plasmids for LentiCRISPRv2-TLR3 and LentiCRISPRv2-RIG-I were generated using protocols established by the Zhang Lab[11]. All oligodeoxynucleotides were ordered from Integrated DNA Technologies (IDT) (Supplementary Table 1). The template for HIV-1 5’ Leader (pNL4.3) was provided by the lab of Dr. Marc Johnson. The templates for the PRRSV 3’ UTR and PV5 were ordered as gBlocks from IDT and cloned into pcDNA3.1+.

Low and high molecular weight poly(I:C) and the 3p-hpRNA were obtained from InvivoGen. The antibodies used for western blot included anti-TLR3 D10F10 (Cell Signaling Technologies Cat#6961), anti-RIG-I D14G6 (Cell Signaling Technologies D14G6 Cat #3743), anti-Beta actin C4 (Santa Cruz Biotechnologies Cat#sc-47778 HRP), and anti-rabbit HRP (GeneTex Goat anti-rabbit Cat#GTX213110-01).

### Site Directed Mutagenesis

Primers for site directed mutagenesis were designed using the Takara Bio In-Fusion Cloning primer design tool and ordered from IDT. FLAG-TLR3 was amplified by PCR using the mutant primers and Phusion High-Fidelity DNA polymerase (ThermoFisher) using manufacturer recommendations. PCR product was digested using DpnI (New England Biosciences) then transformed into competent DH5α *E. coli* (prepared in house). Colonies were screened for successful mutants by Sanger sequencing at the MU Genomics and Technology Core.

### In vitro transcription

RNA was generated by standard *in vitro* transcription (IVT). The region of interest was amplified via PCR using primers including a T7 promoter sequence on the 5’ end of the forward primer. If necessary, the correctly sized amplicon was purified from an agarose gel (GeneJet Gel Purification Kit). PCR product was added as is to a mixture of 5-10% DMSO, 2 mM each NTP, 10X IVT Buffer (50mM Tris-HCl pH 7.5, 15mM MgCl2, 5 mM DTT, 2mM spermidine), 40 U/mL RiboLock RNase Inhibitor (ThermoFisher Scientific), and T7 RNA polymerase (purified in-house). The transcription reaction was allowed to proceed for 16-24 hours at 37 °C prior to quenching with denaturing loading buffer (95% formamide, 5 mM EDTA pH 8.0, 0.025% SDS, 0.025% bromophenol blue).

RNA was resolved on a 4-8% 8M Urea-PAGE gel, depending on the product size. The RNA was identified on the gel by UV-shadow and excised with a clean razor. RNA was extracted from the gel via the “crush and soak” method[12]. Briefly, RNA containing gel was cut into small pieces (∼1 mm) and placed in a tube with 300 mM sodium acetate. The tube was then mixed end-over-end in a cold room for up to 24 hours. Supernatant was removed and mixed with 3 volumes of cold ethanol. RNA was allowed to precipitate at -20 °C for at least one hour or up to overnight. The RNA was then pelleted by centrifugation at 20,000 x g for 15 minutes at 4 °C, decanted, then washed with 1 mL cold 70% ethanol, centrifuged, and allowed to air-dry before resuspension in nuclease-free water.

### Cell Maintenance

HEK293FT cells were obtained from Invitrogen (Carlsbad, CA). HEK293FT cells and derivate lines were maintained at 37 °C and 5% CO_2_ in DMEM (Cytiva) supplemented with 7.5% FBS (Gibco) and 2 mM L-glutamine (Cytiva). Cells were seeded into BioLite Cell Culture Treated Plates (ThermoFisher Scientific).

### NF-κB-eGFP Engineering

HEK293FT cells were seeded to 70% confluence in a 6-well plate and transfected with 450 ng of pSIRV-NFκB-eGFP, 450 ng MLV GagPol, and 100 ng pMD2.G per well using 4 μg polyethylenimine (PEI). After 72 hours, the virus containing media was harvested, centrifuged at 1000 x g to remove cellular debris, and used to infect fresh HEK293FT cells in a 6-well plate. After 48 hours, cells were subjected to limiting dilution and allowed to proliferate. Colonies generated from single cells were then picked and transferred to individual wells of a 96-well plate. Once clonal cells had proliferated, they were screened by flow cytometry to select colonies with low background eGFP expression. These colonies were then treated with poly(I:C) to test the signal to noise ratio of background versus induced eGFP signals. The clonal population with the highest signal to noise ratio was selected as the base clone for the HEK293FT NFκB-eGFP (wildtype) cell line.

### CRISPR/Cas9 Knockout

The *RIGI* and *TLR3* genes were edited using the LentiCRISPRv2 system[11]. RIG-I and TLR3 guide sequences were first cloned into LentiCRISPRv2 using an established protocol developed by the Zhang laboratory[11]. Lentiviral particles were then generated by co-transfection of HEK293FT cells with 450 ng LentiCRISPRv2-RIG-I or LentiCRISPRv2-TLR3, 450 ng psPAX2, and 100 ng pMD2.G complexed with 4 μg PEI into each well of a 6-well plate. After 72 hours, virus-containing supernatant was collected and pooled, centrifuged at 1000 x g to remove cellular debris, and transferred to a new tube for storage at -80°C. The supernatant was thawed on ice, followed by concentration of viral particles. Briefly, 8 mL supernatant was mixed thoroughly with 2 mL 50% w/v PEG 8000, 850 μL 5M NaCl, and 900 μL PBS. Mixtures were incubated overnight at 4°C. The next day, mixtures were centrifuged at 1500 x g for 45 minutes at 4°C and the viral pellet was then resuspended in 1 mL PBS. HEK293FT cells were transduced with concentrated viral particles in the presence of 6 μg/mL polybrene (Sigma-Aldrich). After 48 hours, cells were transferred to a new plate and selected by supplementing the culture media with 1 μg/mL puromycin (Sigma-Aldrich) for 1 week, with the media and puromycin being refreshed every 2 days. Single cells from the surviving transduced cells were sorted into individual wells of a 96-well plate by limiting dilution. Once proliferated, genomic DNA was harvested (Qiagen DNeasy Blood and Tissue kit) and the corresponding PRR gene was amplified by PCR. The amplicon was then extracted from an agarose gel (GeneJet Gel Extraction Kit) and submitted for Sanger Sequencing (MU Genomics and Technology Core). Chromatograms were subjected to decomposition analysis by Tracking of Indels by Decomposition (TIDE)[13], and clones with observed edits were then analyzed by western blot.

### NFκB-driven eGFP Reporter Activation Assays

Wildtype NF-κB-driven eGFP reporter cells were seeded in 12 or 24 well plates such that they were >90% confluent at the time of ligand treatment. For rescue of function assays, cells were first transfected with the appropriate PRR expression plasmid or empty vector control 24 hours prior to ligand treatment using the TransIT-LT1 transfection reagent (Mirus Bio). For treatments with poly(I:C) or transfected RNA, the ligands were added directly to cell media at the indicated concentrations based on the final volume of media in the well. Transfected RNAs were complexed at a ratio of 4 μg PEI per 1 μg RNA for 20 minutes at room temperature in Opti-MEM before treatment. For treatment with non-transfected, virus-derived RNA generated via *in vitro* transcription, RNA was refolded by melting for 3 minutes at 95°C then allowed to cool for 10 minutes at room temperature before being diluted in serum-free DMEM and added dropwise to the cell media. 80 U/mL RNaseOut (Invitrogen) was added concurrently with each RNA. 20-24 hours after treatment, cells were collected using TrypLE Express (Gibco), fixed in 2% paraformaldehyde for 20 minutes at room temperature, washed twice with 1X PBS, and subjected to flow cytometry analysis on a BD Cytoflex (BD Biosciences). Alternatively, eGFP fluorescence in cells seeded in a 96-well plate format was measured using a CLARIOstar Plus fluorescent plate reader. For this approach, paraformaldehyde was added directly to the wells 20-24 hours after treatment to a final concentration of 2%. Cells were fixed for 20 minutes, then the media was aspirated from the well and replaced with 1X PBS before analysis.

The data for these assays are represented as the mean fold change in measured eGFP fluorescence, relative to the average of the mean population fluorescence intensity of the untreated controls of the same cell type per each independent experiment.

### Western Blot

Cells were collected from confluent 12-well plates using TrypLE Express, washed once with 1X PBS, and resuspended in 100 μL 1X RIPA buffer (Alfa Aesar, Haverhill, MA) supplemented with Pierce Protease Inhibitor tablets (ThermoScientific). For protein addback experiments, 500 ng of the appropriate PRR plasmid was first transfected using PEI 24 hours prior to cell lysate collection. Lysates were incubated on ice for 30 minutes, followed by centrifugation at 14,000 x g for 15 minutes at 4°C to pellet cellular debris. 30 μL of supernatant was mixed with 10 μL of 4X Laemmli buffer containing 5% 2-mercaptoethanol (Sigma-Aldrich), boiled for 5 minutes at 95°C, and electrophoresed on 7.5% Tris-glycine SDS-PAGE. The proteins were transferred to PVDF using Towbin’s buffer (20% methanol). After transfer, the membrane was blocked for 1 hour at room temperature with 5% (w/v) non-fat dry milk in 1x TBS-T (Tris-buffered saline with 0.1% Tween 20). The membrane was then incubated overnight at 4°C with primary antibody in 5% milk TBS-T supplemented with 0.02% sodium azide. The next day, the blot was washed for 15 minutes with 1X TBS-T three times then incubated with secondary antibody in 5% milk TBS-T for 1 hour at room temperature before repeating the TBS-T washes three times. Blots were imaged using SuperSignal West Pico PLUS Chemiluminescent Substrate (Thermo Fisher) on a LI-COR Odessey XF (LICORbio). Blots were rinsed in TBS-T for 15 minutes then directly incubated with HRP-conjugated B-actin antibody (Santa Cruz, 1:2000) for 1 hour at room temperature in 5% milk TBS-T without stripping and washed and imaged as described above.

### FLAG-TLR3 Mediated RNA Pulldown

TLR3 or TLR3/RIG-I double KO cells were seeded at 1 x 10^6^ cells per well in a 6-well plate. The next day, cells were transfected with 1.5 μg FLAG-TLR3 plasmid or pcDNA3.1 empty vector using TransIT-LT1 (Mirus Bio) per the manufacturer’s instructions. After 48 hours, serum-containing media was removed from the cells and replaced with pre-warmed serum-free DMEM. The cells were allowed to equilibrate for 1 hour at 37 °C. Meanwhile, the RNA was refolded by denaturation at 95 °C for 3 minutes followed by slow cooling to room temperature. Each well was then treated with 10 picomoles of each RNA combined into a master mix and 40 U/mL of RiboLock RNase inhibitor (ThermoFisher Scientific). Cells and RNA were incubated together for 30 minutes at 37 °C to allow internalization of the RNA. RNase A was then added to degrade non-internalized RNA at a final concentration of 1 μg/mL, followed by incubation for 5 minutes at 37 °C. Cells were lifted from the wells using TrypLE Express, pelleted, and washed twice with ice-cold 1X PBS in a refrigerated centrifuge to halt internalization. Samples were divided into half by volume, with one half being added directly to TRI Reagent (Sigma-Aldrich) for RNA isolation of the surviving internalized RNA input. The remaining cells were fixed on ice for 30 minutes using a solution of 0.6% formaldehyde in PBS. Ice-cold glycine was then added to a final concentration of 250 mM and incubated on ice for 20 minutes to quench the formaldehyde crosslinking. After crosslinking and quenching, cells were washed twice with ice-cold PBS, pelleted, and lysed on ice for 30 minutes using 100 μL 1X RIPA buffer containing protease and RNase inhibitors. Insoluble debris was pelleted by centrifugation at 14,000 x g for 15 minutes. The supernatant was transferred to tubes containing 30 μL (packed volume) anti-FLAG M2 magnetic beads (Sigma) that had been first equilibrated by washing four times with PBS then blocking with a solution of PBS, 40 U/mL RiboLock, and 20 μg/mL yeast tRNA (Ambion/ThermoFisher Scientific). Beads and samples were incubated with rotation for 2 hours at room temperature. The beads were then washed three times with 1X PBS, allowing 5 minutes of rotation between each wash, then resuspended in 100 μL bead elution buffer (50 mM Tris-HCl pH 7.0, 10 mM DTT, 1% SDS, 5 mM EDTA) and heated at 70 °C for 45 minutes to reverse the formaldehyde crosslinks. Finally, the supernatant was removed from the beads and added to TRI Reagent for RNA isolation. RNA was converted to cDNA using the high-capacity cDNA reverse transcription kit (Applied Biosciences/ThermoFisher Scientific). qPCR was performed using FisherBrand SYBR Green qPCR Master Mix in a StepOnePlus qPCR machine and analyzed in the corresponding software.

### Differential Gene Expression

Cells were seeded into three 60 mm dishes per cell line and grown separately for two days. RNA was isolated from each cell line using the RNeasy Plus Mini Kit (Qiagen) and submitted to the MU Genomics Technology Core for library preparation and paired-end sequencing on an Illumina NovaSeq X. Sequencing data was processed using MU’s high-performance computing research cluster, Hellbender. In brief, quality control was performed on the FASTQ samples using fastp[14]. Samples were aligned to the genomes using STAR[15] and the annotated genome assembly Homo_sapiens.GRCh38.111.gtf. Read counts were then analyzed using R version 4.5.1[16] with RStudio[17] used for markdown. Differential expression analysis was accomplished using both edgeR[18] and DESeq2[19], but primarily the latter. Apeglm[20] was used for shrinkage estimates regarding fold changes between contrasting KO lines. KEGG analysis was performed using limma[21]. Plots were generated using default R packages, ggplot2[22], or pheatmap[23].

## Results

### Generation and Validation of HEK293FT NF-κB-driven eGFP Reporter TLR3 and RIG-I Knockout Cell Lines

The activation of either RIG-I or TLR3 results in the phosphorylation and nuclear translocation of the pro-inflammatory transcription factor NF-κB[24]. Traditional methods of determining NF-κB activity, namely luciferase assays and western blots, are relatively time-intensive and costly. Therefore, we decided to stably introduce an enhanced green fluorescent protein (eGFP) reporter driven by a minimal promoter containing repeats of the NF-κB response element in HEK293FT cells as a quicker, economical alternative for measuring PRR-mediated NF-κB activation. We chose HEK293FTs due to their high transfection and transduction efficiency, rapid growth in minimal media, and general ease of handling[25]. Additionally, we wanted a system in which it would be simple and cost-effective to introduce tagged or mutated constructs as a means of studying RNA-protein interactions. HEK293FT cells are suitable for this purpose due to their strong protein expression profile and because 293 derivatives express few other endogenous PRRs, which are typically at low levels and lack co-receptors required for effective signaling[26–28].

To engineer these cells, wildtype HEK293FTs were transduced with VSV-G-pseudo-typed MMLV gammaretroviral particles carrying the gene for eGFP downstream of a minimal promoter containing five repeats of the NF-κB response element sequence (5’ GGGGACTTTCC 3’). Single cells were isolated and expanded, and the clone with the highest signal in response to poly(I:C) and lowest background fluorescence was selected for further engineering (denoted here as the wildtype/WT) (Figure S1). From this clonal reporter cell line, we then generated knockout (KO) cell lines for RIG-I (denoted RIG-I KO), TLR3 (denoted TLR3 KO), and both RIG-I and TLR3 (denoted here as the double KO) (Figure 1A) by transducing the wildtype reporter with LentiCRISPRv2[11] particles containing an expression cassette encoding Cas9, puromycin resistance, and a guide RNA (gRNA) for *RIGI* or *TLR3* (Table S1) selected from the GeCKO v2 library[11]. Clonal populations were expanded and screened following puromycin selection and single-cell seeding. The double knockout was generated first by establishing the RIG-I knockout line, then subsequently targeting the *TLR3* gene and selecting clones through limiting dilution due to existing puromycin resistance.

**Figure 1.**
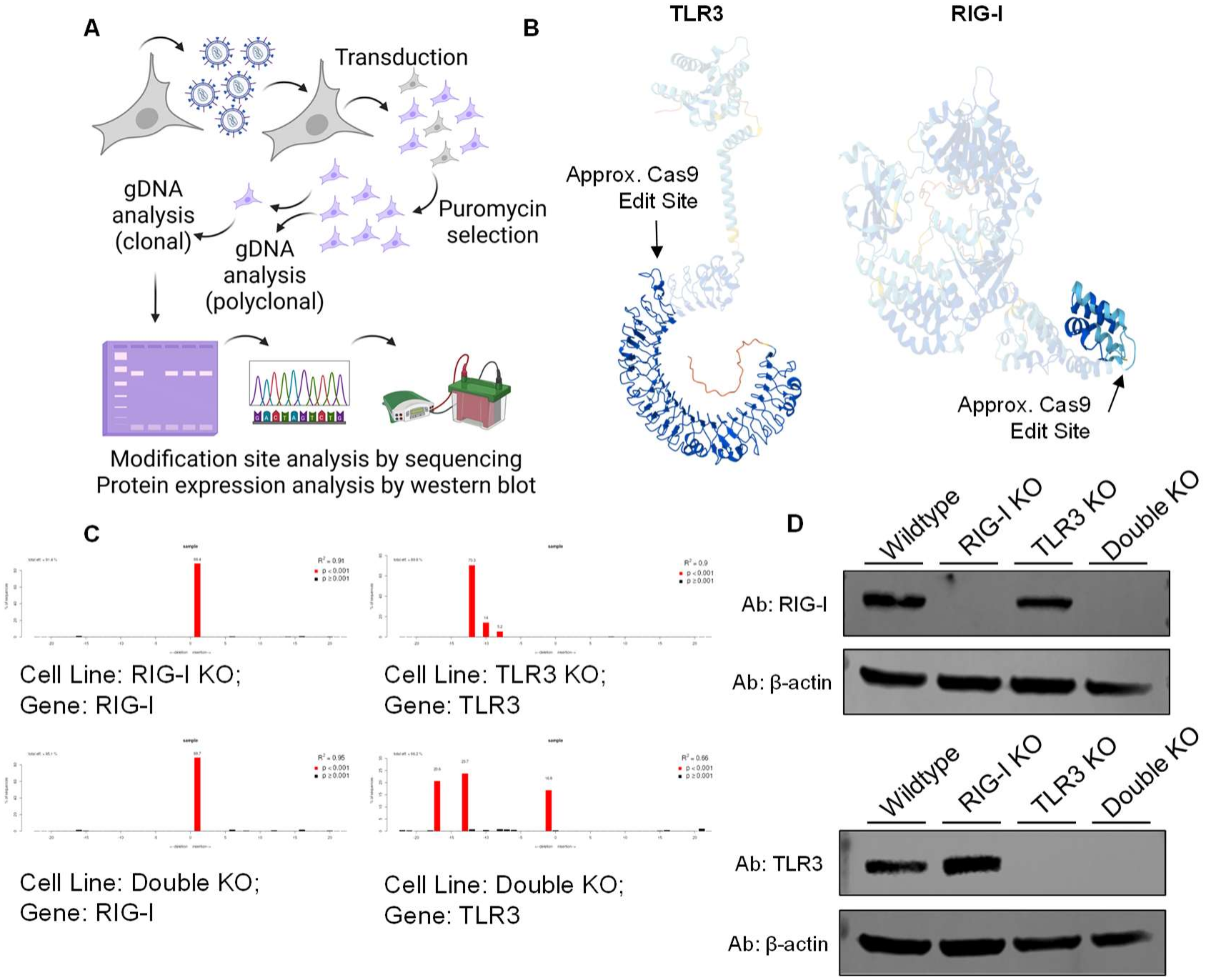
A) Schematic representing the engineering of the knockout cell lines via CRISPR/Cas9. Figure made with BioRender. B) Approximate edit sites of the PRR genes mapped to the AlphaFold3 predicted structures of the TLR3 and RIG-I. The TLR3 edit site corresponds to leucine-rich repeat 18 and the RIG-I edit site corresponds to the first CARD. Color of structure indicates predicted local distance difference test (pLDDT) score. Dark blue is very high (pLDDT > 90), teal is confident (90 > pLDDT > 70), yellow is low (70 > pLDDT > 50), orange is very low (pLDDT < 50). C) Decomposition analysis of chromatograms showing relative abundance and placement of INDELs in each cell line. D) Western blots probing for full length RIG-I or TLR3.

CRISPR/Cas9 knockouts depend on loss-of-function frameshifts introduced in the genomic sequence via insertions or deletions (Indels) generated by the error-prone repair of DNA double strand breaks[29]. Figure 1B displays the approximate location of the edit site mapped to a prediction model of the protein structure, generated by AlphaFold3[30]. The *RIGI* edit site is located within the first CARD domain and the *TLR3* edit site is located early in leucine-rich repeat 18. For each KO, we screened for Indels by amplifying the *RIGI* or *TLR3* genes from the genomic DNA of each clone and analyzing the amplicon via TIDE sequence trace decomposition[31] (Figure 1C). We observed a single +1 insertion in the RIG-I KO which remained in the double KO, while in the TLR3 KO and double KO, we observed 3 edits in the *TLR3* gene (-8, -10, -12 and -1, -13, -17, respectively). We speculate that these observations correspond with those establishing that HEK293 and derivative lines exhibit a hypotriploid karyotype[32,33]. While one *TLR3* edit in the TLR3 KO remains in-frame, detectable protein signal was not observed by western blot (Figure 1D), with all KOs exhibiting the expected loss of detectable protein.

### Differential activation of RNA-sensing PRRs by structured RNA

In a cell culture system, RIG-I and TLR3 can be preferentially targeted by taking advantage of their differing subcellular locations[34]. RIG-I is localized to the cytosol[35], while TLR3 is a membrane bound protein that senses RNA in endolysosomal lumens[36]. Therefore, free RNA in media that is endocytosed primarily activates TLR3, while RNA complexed with a transfection reagent escapes the endosome to interact with and activate RIG-I (Figure 2A). We tested this model with our reporter cells, measuring the increase in eGFP expression via flow cytometry as a marker of NF-κB activity. We observed that the wildtype and RIG-I KO cells, which retained expression of TLR3, responded strongly to free poly(I:C) in a dose-dependent manner (Figure 2B). Meanwhile, responses to free poly(I:C) in the TLR3 and double KO cell lines, which no longer express TLR3, were attenuated. Interestingly, the RIG-I KO cells displayed a higher mean fluorescence in response to free poly(I:C) than the wild-type cells, likely corresponding with higher TLR3 expression levels observed by western blot (Figure 1C). Wild-type and TLR3 KO cells, which retain RIG-I, responded to transfected poly(I:C), while there was no observable eGFP signal produced by the RIG-I and double KOs via the same delivery route (Figure 2C).

**Figure 2.**
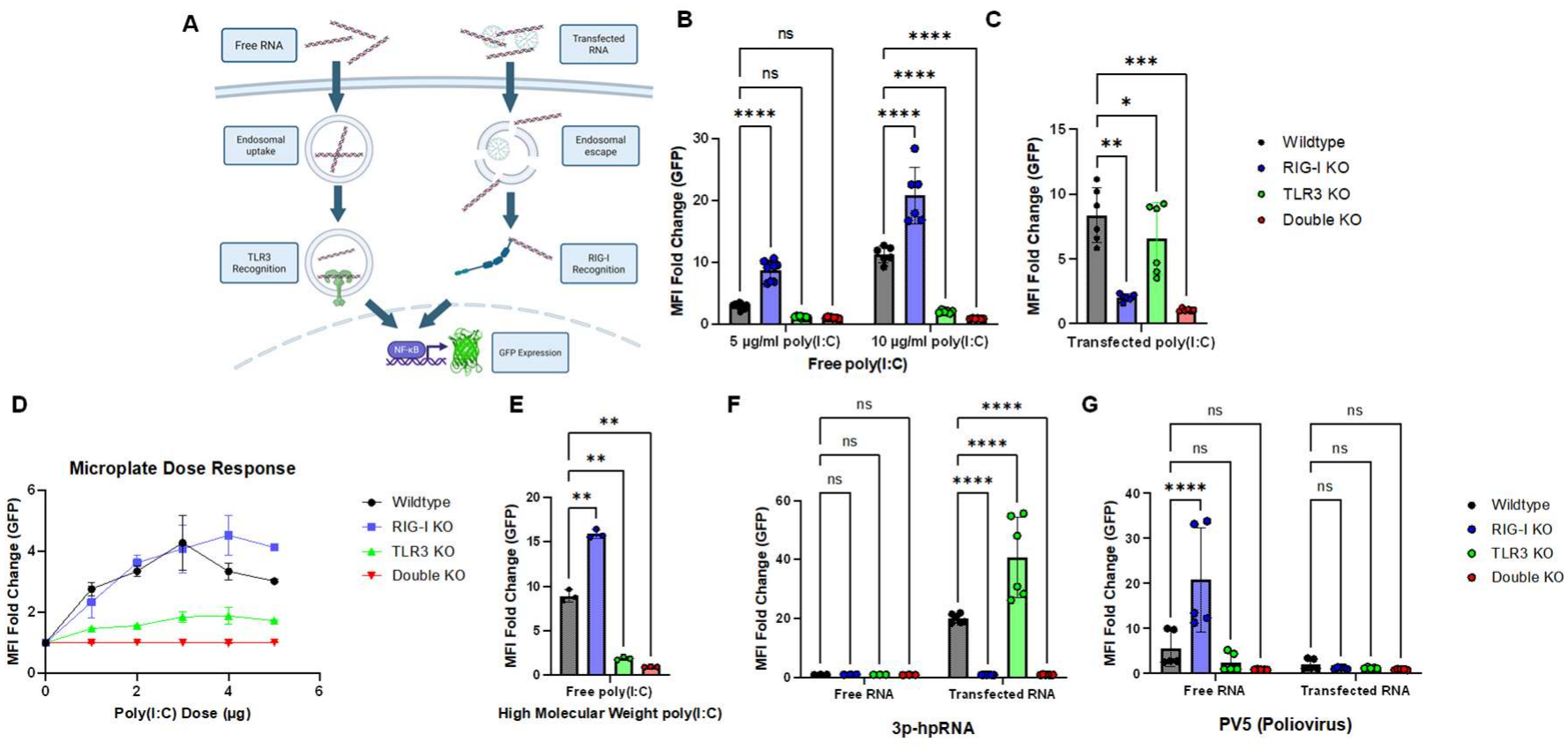
A) Schematic representing targeting of each pattern recognition receptor. Free RNA is endocytosed and primarily interacts with TLR3. Transfected RNA escapes the endosome and interacts with RIG-I in the cytosol. Both proteins initiate pro-NF-kB signaling cascades that result in increased GFP production. Data are reported as the increase in mean fluorescence intensity, measured by flow cytometry unless specified, compared to the average fluorescent of the untreated controls of the same cell line 20-24 hours after treatment. Figure made with BioRender. B) Response to free poly(I:C). C) Response to 5 μg/ml poly(I:C) transfected with 4 μg/ml PEI. D) Dose response of reporter cells measured by fluorescent plate reader. E) Response to 5 μg/ml high molecular weight poly(I:C), F,G) Response to 10 μg/ml free RNA and 2 μg/ml transfected RNA.

Notably, there was a slight but observable increase in eGFP fluorescence in the TLR3 KO cells in response to free poly(I:C), and in the RIG-I KO in response to transfected poly(I:C), that was not observed in the double KO. We attribute this signal to the cross-reactivity of poly(I:C) between RIG-I and TLR3; poly(I:C) can be transported from endosomes to the cytosol via SIDT2[37], while RNA escape from the endosome is dependent on complexation efficiency[38,39]. Indeed, others have demonstrated that free poly(I:C) can reach the cytosol and activate RIG-I in the absence of TLR3[40]. These data exemplify why care is important in attributing functional outcomes of RNA sensing to either RIG-I or TLR3.

We next tested whether the fluorescent reporter assay could be adapted to a 96-well plate format with a fluorescent plate reader, with the goal of reducing the amount of RNA required for the assay. While we observed the same overall expected phenotype, the 96-well plate format required higher doses of poly(I:C) to achieve a noticeable change in eGFP fluorescence (Figure 2D). Following this observation, we found 24 and 48 well-plates to be optimal for throughput while requiring less overall ligand.

We then moved to testing the cross-reactivity of RIG-I and TLR3 RNA sensing by treating these cells with RNA ligands demonstrated or predicted to be specific for either RIG-I or TLR3. First, we used high-molecular weight (HMW) poly(I:C). HMW poly(I:C) is a stronger ligand for TLR3 than low molecular weight poly(I:C), likely by allowing for the formation of higher order oligomers along the length of the RNA[41,42]. However, while HMW poly(I:C) activated the WT and RIG-I cells more than standard low molecular weight poly(I:C) at a similar dose (Figure 2E), we again observed a slight response in the TLR3 KO cells that was not observed in the double KO cells. Since the average weight of HMW poly(I:C) is 1.5 – 8 kb and RIG-I preferentially binds short RNA (<500 bp), we expected long RNA to be a poor RIG-I agonist. However, RIG-I has been previously reported to bind to HMW poly(I:C) [43]; because this signal is not present in the double KO, we expect the observed eGFP expression to also be attributable to slight RIG-I activation.

Next, we utilized the RIG-I specific agonist 3p-hpRNA from Invitrogen. Indeed, free 3p-hpRNA did not activate the TLR3-expressing cells (wildtype and RIG-I KO), while transfected 3p-hpRNA activated only RIG-I-expressing cells (wildtype and TLR3 KO) (Figure 2F). Next, we tested a single-stranded segment of the poliovirus genome previously reported to activate TLR3 (PV5)[44]. The PV5 RNA was a strong TLR3 agonist but also caused moderate RIG-I activation, both from free and transfected RNA in the TLR3 KO but not the double KO (Figure 2G).

To support this evidence of TLR3 interacting with structured ssRNA, we set out to determine whether our cell culture system would support pulldown of structured viral RNA in complex with FLAG-tagged TLR3. For this experiment, we utilized the poliovirus genome segment PV5 (630 nucleotides), a pseudoknot structure from the porcine respiratory and reproductive syndrome virus (PRRSV) capable of activating both RIG-I and TLR3 in porcine cells[45], (151 nucleotides), and the highly structured HIV-1 5’ leader sequence (354 nucleotides) (Figure S3,

Table S2). These RNAs were chosen due to their complex structural architectures spanning diverse lengths and origins. Using this method, we observed enrichment of all three RNA species in FLAG-TLR3 immunoprecipitates relative to the empty-vector control (Figure S4A-C), supporting the interaction of TLR3 with structured ssRNA and helping to establish this platform as suitable for further interaction studies. Although we observed more RIG-I dependent activation than TLR3 dependent activation for the HIV-1 5’ leader sequence (Fig S4D), we still saw evidence of TLR3-mediated RNA pulldown (Fig S4A). These observations together suggest that not all RNA that binds TLR3 results in NF-κB activity, which has also been observed previously[46].

Together, these data establish the reporter cell panel, combined with delivery-route control and the double knockout, as a system for attributing RNA-induced NF-κB activation to TLR3 or RIG-I across structurally diverse ligands whose receptor preferences are not predicted by RNA length or by activity reported in other species.

### Rescue of phenotype by FLAG-tagged PRRs

While the structural architecture of RNA evidently influences immune responses, we also aim to study how naturally occurring polymorphisms in PRRs may impact the biochemical interactions with those structures. Therefore, to confirm that we can express genetic variants of RIG-I and TLR3 as well as to further validate our KOs, we tested whether expression and function of each PRR could be rescued by transient expression of FLAG-tagged RIG-I or TLR3 constructs. 48 hours after transfection, expression of both RIG-I (Figure 3A) and TLR3 (Figure 3B) was observed by western blot. Notably, we observed that TLR3 overexpression shifted the observed TLR3 band from the 70 kDa N-terminal fragment (Figure 1D) to the 130 kDa full length, fully glycosylated form of TLR3[47]. Expression of FLAG-RIG-I in the RIG-I and double KO, as compared to no transfection or empty vector transfection, was sufficient to rescue the response to transfected poly(I:C) (Figure 3C). We observed high background fluorescence upon RIG-I expression, likely attributable to high basal signaling overcoming natural regulation mechanisms[48]. Rescue of the NF-κB-driven response to free poly(I:C) was also observed when expressing FLAG-TLR3 in the TLR3 and double KO (Figure 3D). Furthermore, mutations to the canonical poly(I:C) interacting residues H39, H60, H108, and H539[49] did not rescue the TLR3 response in the TLR3 KO and double KO, while the TLR3 L412F mutant did (Figure 3E,F).

**Figure 3.**
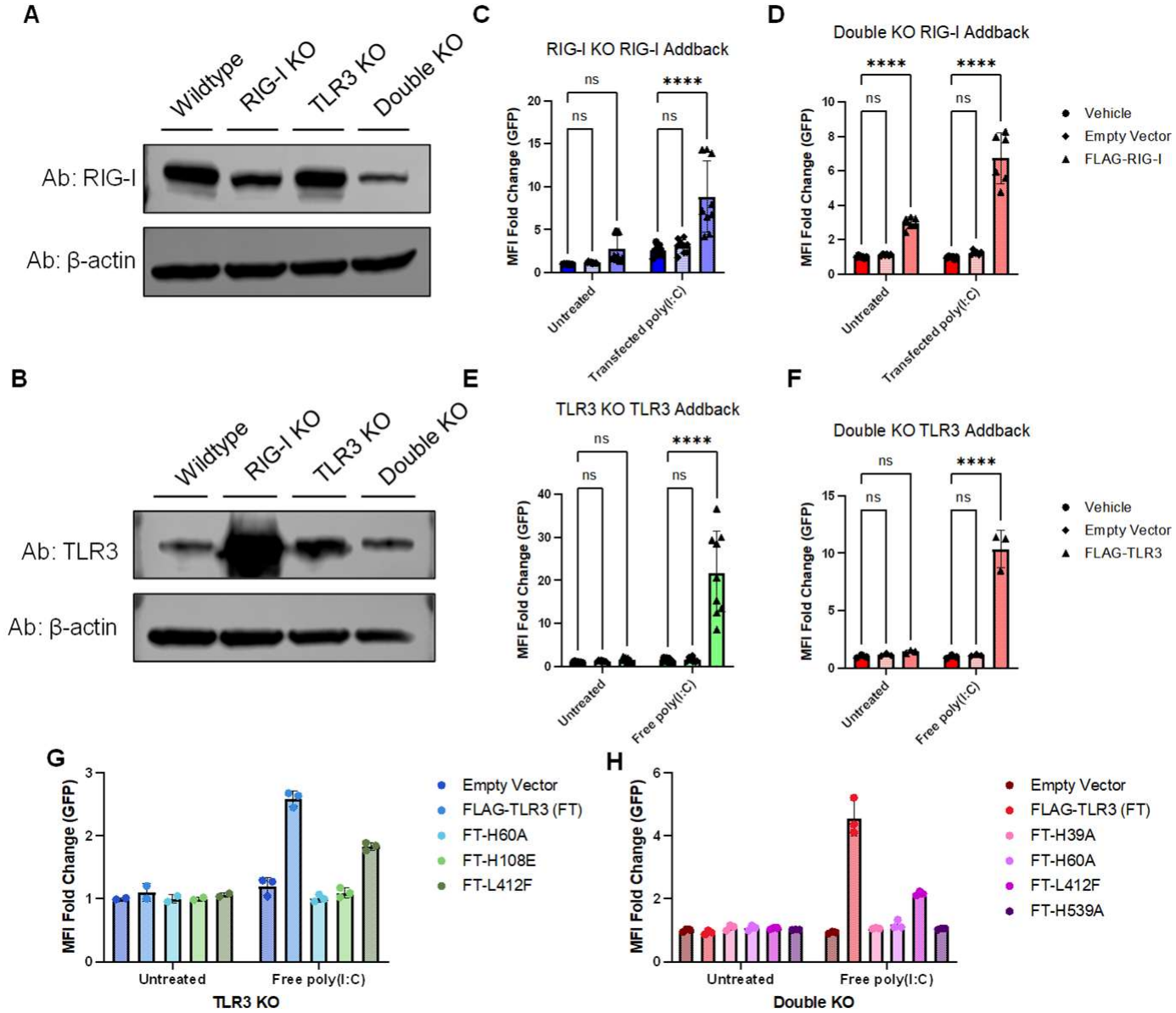
Western blot probing for RIG-I in cells transfected with FLAG-RIG-I (A) and probing for TLR3 in cells transfected with FLAG-TLR3 (B). FLAG-RIG-I or the empty vector pcDNA3.1 were transfected into the RIG-I KO (C) and the double KO (D), which were then treated with 2 μg/ml transfected poly(I:C). FLAG-TLR3 or the empty vector were transfected into the TLR3 KO (E) or the double KO (F) and treated with 10 μg/ml free poly(I:C). The empty vector, FLAG-TLR3, or the indicated FLAG-TLR3 mutant were transfected into the TLR3 KO (G) or the double KO (H) and treated with 10 μg/ml poly(I:C).

These results further support the observations that the eGFP response phenotypes are due to the specific PRR KOs.

### Key Inflammatory Signaling Pathways are influenced by the absence of TLR3 and RIG-I

Both TLR3 and RIG-I activate overlapping signaling networks, but the extent to which they differ has been poorly explored, particularly outside of poly(I:C) challenge. Making contrasts between the changes in the transcriptome of each KO, which are presumably driven primarily by loss of the basal signal of each PRR, should illuminate the signaling networks of each protein that are unique or those that overlap and build a baseline for comparison of activation upon challenge with structured RNA. Additionally, although HEK293 cell genomes are generally stable over large passage numbers, the multiple rounds of selection required to generate this panel could have introduced genetic variation. To examine these features, we grew several populations of each KO separately before harvesting total RNA for sequencing on an Illumina NovaSeqX. Differential gene expression analysis was then performed using DESeq2 as described in the methods section.

Principle component analysis separated the four lines along axes corresponding to their respective genotype (Figure 4A). PC1 accounted for 64% of the variance and separated the RIG-I-expressing cell lines (wildtype and TLR3 KO) from the RIG-I-deficient cell lines (RIG-I KO and double KO), while PC2 accounted for 26% of the variance and separated the TLR3-expressing cell lines (wildtype and RIG-I KO) from the TLR3-deficient cell lines (TLR3 KO and double KO). The observation that each of the two dominant components tracks a single edit indicates that the majority of the transcriptional variance across the panel can be attributed to loss of the targeted receptors rather than to clonal drift acquired during selection and passage.

**Figure 4.**
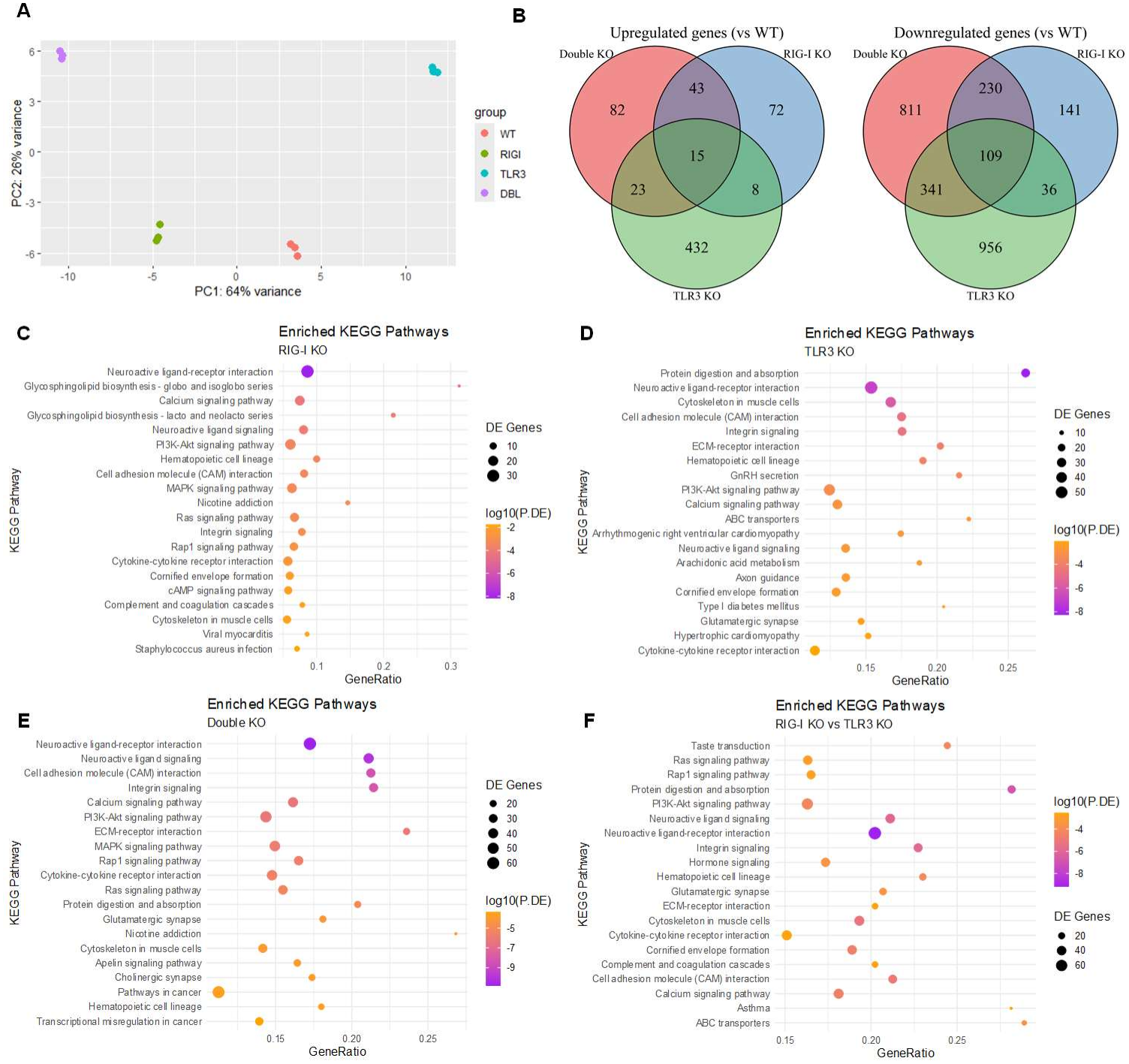
A) PCA plot of the top 500 differentially expressed genes. B) Venn diagram of overlapping genes that are upregulated or downregulated compared to wildtype with log2 fold change >1 and FDR < 0.05. C-F) Top 20 KEGG pathways most overrepresented by differentially expressed genes in a given comparison with log2 fold change >1 and FDR < 0.05. Lists are ranked in order of P.DE (padj for the set of differentially expressed genes).

Consistent with its derivation from the RIG-I KO cell line, the double KO cell line clusters in closer proximity to the RIG-I KO than the TLR3 KO. Each knockout yielded substantially more downregulated than upregulated genes relative to the wildtype reporter line (log2FC > 1, padj < 0.05): 516 versus 138 in the RIG-I KO, 1,442 versus 478 in the TLR3 KO, and 1,491 versus 163 in the double KO (Figure 4B). Most differentially expressed genes were only modestly changed, with a rapid decline in gene number as the threshold was raised from log2FC > 0.585 (1.5-fold) (Figure S4). The TLR3 KO contributed the largest number of uniquely changed genes (432 upregulated, 956 downregulated). Notably, the TLR3 and double KO lines shared more uniquely downregulated genes with each other (341) than the RIG-I and double KO lines (230), despite the double KO having been derived from the RIG-I KO (Figure 4B).

We next used limma KEGG analysis[21] to identify pathways overrepresented among the differentially expressed genes in each KO relative to the wildtype, and between the RIG-I and TLR3 KO (Figure 4C–F). Nine pathways appeared among the top 20 in all four comparisons, including neuroactive ligand-receptor interaction, neuroactive ligand signaling, integrin signaling, and cell adhesion molecule interaction. The prominence of neuroactive gene sets is consistent with prior reports that HEK293 cells and their derivatives arose from a neuronal or adrenal precursor rather than from kidney epithelium[50]. PI3K-Akt signaling, calcium signaling, and cytokine-cytokine receptor interactions were likewise represented in all four comparisons, indicating that these pathways are influenced by both receptors, though each KO altered distinct subsets of genes within them. By contrast, Rap1, Ras, and MAPK signaling appeared among the top 20 pathways for the RIG-I KO (Figure 4C) and the double KO (Figure 4E) but not for the TLR3 KO (Figure 4D); MAPK genes did emerge for the TLR3 KO when the threshold was relaxed to any log2FC > 0 with padj < 0.05 (Figure S6). This suggests that TLR3 contributes to the expression of a broader set of MAPK pathway genes, but to a smaller degree than RIG-I. The NF-κB signaling gene set was not overrepresented in any comparison, indicating that loss of either receptor does not substantially remodel the transcript-level composition of the pathway on which our reporter depends.

To identify the genes contributing most strongly to the observed enrichments, we examined pathway members using a more stringent cutoff of log2FC > 2 in at least one comparison (Figure 5A-F). Many genes showed an apparently additive effect in the double KO, with fold changes that were modest in each single knockout becoming more pronounced when both receptors were absent. This was most evident among integrin and collagen genes, including COL4A3, COL4A4, ITGA11, ITGA9, and RELN (Figure 5A, E), which were also the principal contributors to several of the enriched pathways and likely represent networks regulated by both receptors.

**Figure 5.**
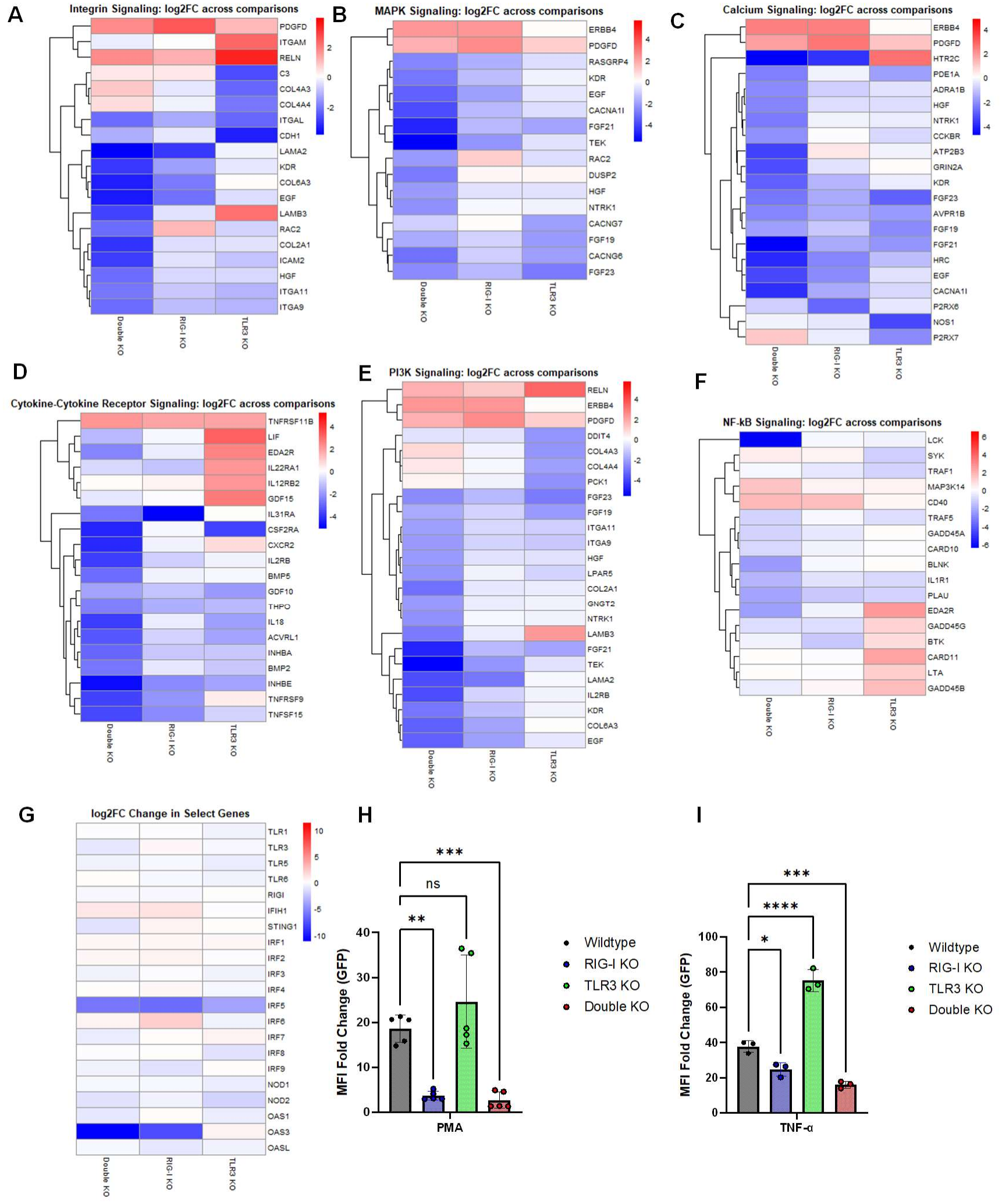
A-E) Heatmaps of genes differentially expressed in the knockout lines, compared to wildtype, from select top KEGG pathways. Only genes with a log2 fold change > 2 and FDR < 0.05 in at least one comparison are shown. Red represents log2 fold change increase compared to wildtype, while blue represents a decrease F) Heatmap of genes with log2 fold change >1 and FDR < 0.05 differentially expressed in the NF-κB signaling KEGG pathway. G) Heatmap of differential expression of select genes related to innate immune sensing and signaling pathways. H) Increases in eGFP fluorescence in cellular reporters in response to 1 μg/ml PMA and (I) 0.5 ng/ml recombinant TNF-α.

We also observed multiple changes among pro-inflammatory and immune signaling genes (Figure 5E). A subset of cytokines and cytokine receptors were specifically upregulated in the TLR3 KO, including LIF, GDF15, EDA2R, IL22RA1, and IL12RB2. Conversely, several interleukin and TNF family members were downregulated in the RIG-I and double KO lines while remaining largely unchanged in the TLR3 KO, including IL31RA, IL2RB, TNFRSF9, and TNFSF15. Meanwhile, the NF-kB pathway was relatively untouched (Figure 5F), supporting the validity of direct comparisons between the NF-kB reporters of these cells. Among other nucleic acid sensing and interferon pathway components (Figure 5G), OAS3 was one of the most strongly downregulated genes in the RIG-I and double KO lines. In these lines, RIG-I transcript levels were slightly reduced, as expected for the edited allele, while TLR3 and MDA5 were modestly increased. This observation was consistent with compensatory adjustment of dsRNA sensing capacity and with the elevated TLR3 protein and poly(I:C) response observed in the RIG-I KO (Figures 1C and 2B). Other PRR signaling components, including STING1, IFIH1 (MDA5), and the majority of the IRF transcription factor family showed slightly altered transcription patterns, though IRF5 was strongly downregulated in each line.

To test whether these transcriptional changes extended to NF-κB signaling downstream of the receptors themselves, we treated each line with the PKC agonist PMA (phorbol-12-myristate-13-acetate), which activates NF-κB independently of TLR3 and RIG-I (Figure 5H). The response of the cell lines differed substantially, with the TLR3 KO responding roughly twofold more strongly than the wildtype, while the RIG-I and double KO lines responded approximately threefold less. Because TNFRSF1A was not among the differentially expressed genes in any line, we did not expect the lines to differ in their response to exogenous recombinant TNF-α; however, TNF-α demonstrated a similar response pattern (TLR3 KO > wildtype > RIG-I KO > double KO; Figure 5I), despite engaging NF-κB through a receptor distinct from both PMA and the PRRs.

Two observations argue that this reflects altered pathway responsiveness rather than clonal variation in reporter expression. First, the RIG-I KO responds more strongly than the wildtype to free poly(I:C) (Figure 2B) yet less strongly than the wildtype to both PMA and TNF-α; a difference in reporter copy number or integration site would be expected to shift all stimuli in the same direction. Second, our transcriptomic data identify remodeling of pathways that converge on NF-κB activation, including PI3K-Akt and MAPK signaling (Figure 4C–F) and multiple cytokine and TNF family receptors (Figure 5F), without enrichment of the NF-κB gene set itself (Figure 5F). This is consistent with a change in the signaling capacity of the pathway rather than in the abundance of its transcripts. While PKC and PI3K have been reported to regulate TLR3 and RIG-I signaling[51,52], to our knowledge neither receptor has been described to directly influence PKC activity or expression, and the mechanism underlying this reciprocal relationship remains to be determined.

Overall, knockout of either RNA sensor was sufficient to remodel extracellular matrix and integrin interactions, the basal expression of several signaling and regulatory pathways, and the responsiveness of NF-κB to stimuli acting independently of both receptors. The extent to which these changes influence immune sensing of viruses will be addressed in continuation of this work.

## Discussion

The sensing of nucleic acid by the innate immune system is critical for the response to pathogens and the return to and maintenance of cellular homeostasis. Further, dysregulation of this immune sensing or of host nucleic acids also leads to harmful autoimmunity. Therefore, the precise knowledge of motifs and structures that modulate nucleic acid sensing holds immense potential for therapeutic design and understanding disease pathologies. However, our knowledge of immunomodulatory RNA species and the responses they generate are still lacking. Both RIG-I and TLR3 are commonly activated using poly(I:C), a synthetic RNA that is a particularly strong agonist for both proteins but not uniquely targeted to either. Poly(I:C), while a useful tool for basic science experiments, is challenging to use clinically[53,54] and alternative strategies are needed, which can be guided by structural insights into interactions with unique RNAs. Both proteins also signal through partially overlapping protein networks, making distinctive outcomes difficult to distinguish. Here we have described the engineering of RIG-I and TLR3 knockout immune reporter cells, generated in parallel, as tools for the study of RNA-PRR interactions and RNA-induced signaling outcomes, with a focus on RNA sequences and structures that may be encountered during the course of an infection, whether virus or host-derived. We also expect this system to be useful for the study of how RNA modifications and PRR mutations influence immune outcomes.

Of the two PRRs highlighted in this paper, RIG-I is arguably better studied, and has more clearly defined RNA recognition requirements. RIG-I sensing depends on the presence of a 5’ tri- or di-phosphate group on the RNA, and recognition is abolished by a 2’O-methylated cap structure[55]. RNA binding causes release of auto-sequestered CARDs (caspase activation and recruitment domain), allowing oligomerization and interaction with downstream receptor MAVS. Curiously, RIG-I has been reported to sense circular RNA[56,57], which do not have a 5’ phosphate. There is also a report of an endogenous RNA G-quadruplex activating RIG-I, potentially with a bound GTP contributing the activating phosphate[58]. Conversely, the long non-coding RNA Lnc-lsmb3 can sequester multiple copies of murine RIG-I[59]. LncATV, a human lncRNA, also negatively regulates RIG-I, though whether it acts through a similar mechanism to Lnc-lsmb3 is unclear[60]. These examples suggest that there is more to learn about RIG-I interactions with RNA.

Comparatively, TLR3 activation is potentially much less restrictive than RIG-I due to TLR3’s large, hydrophilic ligand binding face. TLR3 signaling is initiated when two TLR3 monomers dimerize in such a way that their cytosolic TIR domains can recruit TRIF[61]. As such, any RNA that can stabilize a dimer long enough to recruit TRIF should propagate a signal. A perfectly base-paired dsRNA, such as poly(I:C), can span the length of two monomers with ∼46 base pairs, making contacts with 5 essential residues across two distinct sites per monomer. This is well supported, and recent structural analysis supports a model where TLR3 dimers can also oligomerize along the length of long RNAs, potentially increasing the local concentration of signaling effectors and amplifying the signal[41]. However, several reports indicate that TLR3 can be activated by structurally complex ssRNAs that do not form duplexes long enough to match this canonical model. Most notable is the ssRNA segment from poliovirus, PV5, for which predicted secondary structures do not contain regions with >46 continuous base pairs. Despite the lack of substantial base paired regions, signaling for PV5 was abolished upon mutation of the same 5 residues required for poly(I:C)-mediated signaling through TLR3[44]. Porcine TLR3 can be activated by RNA that can fold into a pseudoknot from the 3’ UTR of PRRSV[45], but the required interacting residues are unknown. More recently, the host snRNA U6 was shown to activate TLR3 after UVB-induced damage, but this interaction required residues in a different LRR than poly(I:C)[62]. Collectively, these observations support the idea that TLR3 can be activated by structured ssRNA and that activation may require distinct interactions as compared to poly(I:C). Here we show that the structured RNA PV5 is immunostimulatory in a TLR3-dependent manner in human cells. Further work is necessary to identify potential motifs and interacting residues that may be common between structured RNAs capable of activating TLR3.

As additional TLR3 residues beyond the 5 canonical RNA binding amino acids may be required for the interaction of ssRNA species, this system will allow us to discover which residues may be critical through the introduction of tagged, mutated PRR plasmids. Several polymorphisms in TLR3 have been reported that alter the pro-inflammatory response during infection by select viruses. Most notable is the TLR3 L412F mutation, which is highly prevalent in Caucasian and Asian populations and increases susceptibility to several viruses including HCMV[63], SARS-CoV-2[64], and HSV-1[65]. Several other polymorphisms in the RNA binding domain of TLR3 increase susceptibility to influenza, including F303S[66], P554S[67,68], and P680L[69], marking several targets for future study.

As previously mentioned, the redundancy of RIG-I and TLR3 in the response to RNA leads to a lack of clarity regarding which genes these PRRs are responsible for regulating. The generation of these KO lines in parallel ideally preserved as much similarity between the cells as possible, with transcriptomic analysis of these cell lines providing clarity with respect to this issue. As with any engineered cell line, a weakness of this approach is that transcriptomes are sensitive to off-target effects that may build up over subsequent passages; ideally, we have minimized this issue with our approach, but it is nevertheless possible and likely that some of the differentially regulated genes identified in our analysis are expressed at a different level due primarily to a change not related to the editing of RIG-I or TLR3.

The insights herein provide further clarity in the contributions of the RNA sensing proteins TLR3 and RIG-I to both pro-inflammatory and anti-viral immune responses, and to cellular homeostasis. RNA sensing is a field that is still growing and holds immense therapeutic potential. Although current RNA-based therapeutics are designed with the goal of avoiding unwanted inflammation, such as through the use of 2’F modified nucleotides, or selectively utilizing inflammatory RNA to enhance immunity, there is still more to be discovered. We expect that these cells will be useful for exploring questions related to RNA recognition and inflammatory gene regulation, and that the system can be easily expanded to study other PRRs, ligands, and signaling pathways.

## Data Availability

The datasets supporting the conclusions of this article are available through Zenodo (DOI 10.5281/zenodo.25303156).

## Author Contribution

BJC and MJL wrote and edited the manuscript. All authors reviewed and approved the manuscript. MJL conceptualized the study. KO cell line engineering was performed by MJL, WJS, MAB, and BJC. Transcriptomics analysis was performed by BJC. All authors contributed to experiments and data collection.

## Ethics

No animal or human subjects were used in this study.

## Acknowledgements

Special thanks to members of the lab of Dr. Donald H. Burke for feedback and encouragement.

## List of Abbreviations

3p-hpRNA: tri-phosphate hairpin RNA
AP-1: activator protein 1
CARD: Caspase activation and recruitment domain
CRISPR: clustered regularly interspaced short palindromic repeats
DBL: double knockout; TLR3/RIG-I KO HEK293FT reporter cell line
DEGs: differentially expressed genes
dsRNA: double-stranded RNA
eGFP: enhanced green fluorescent protein
FDR: false discovery rate
gRNA: guide RNA
HIV-1: human immunodeficiency virus 1
HMW: high molecular weight
Indel: insertion-deletion
IRF3: interferon regulatory factor
IVT: in vitro transcription
kDa: kilo-Dalton
KEGG: Kyoto Encyclopedia of Genes and Genomes
KO: knockout
Log2FC: log2 fold change
MMLV: Moloney murine leukemia virus
NF-κB: nuclear factor kappa B
PCA: principal component analysis
PEI: polyethylenimine
pLDDT: predicted local distance difference test
PMA: phorbol 12-myristate 13-acetate
Poly(I:C): poly-inosinic poly-cytidylic acid
PRRs: pattern-recognition receptors
PRRSV: porcine reproductive and respiratory syndrome virus
PV5: poliovirus RNA segment 5
RIG-I: Retinoic-acid induced gene I
ssRNA: single-stranded RNA
TIDE: Tracking of indels by decomposition
TIR: toll/interleukin-1 receptor domain
TLR3: Toll-like receptor 3
VSV-G: vesicular stomatitis virus glycoprotein
WT: wildtype

## Supplementary Figures, Figure Legends, and Tables

**Supplemental Figure 1.**
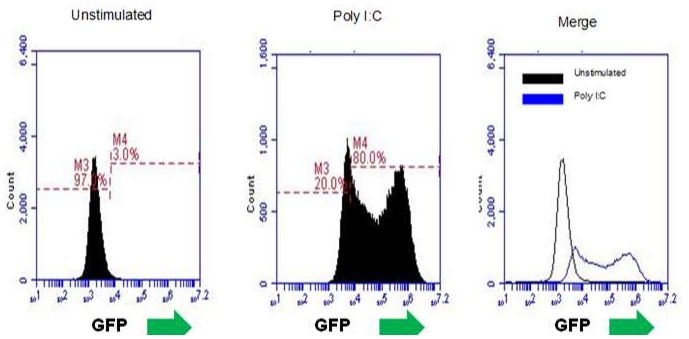
Selection of the wildtype NF-kB GFP reporters, showing the increase in eGFP expression after stimulation with 5 ug/ml poly(I:C).

**Supplemental Figure 2.**
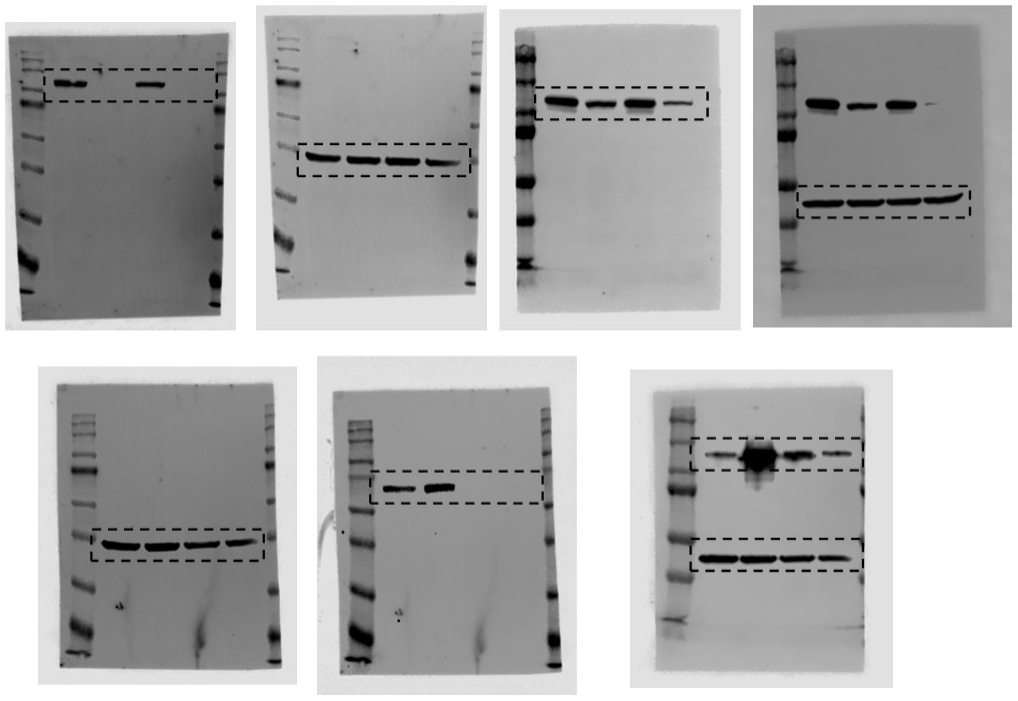
Uncropped western blots. Dashed lines indicate the segment of the image displayed in the main text.

**Supplemental Figure 3.**
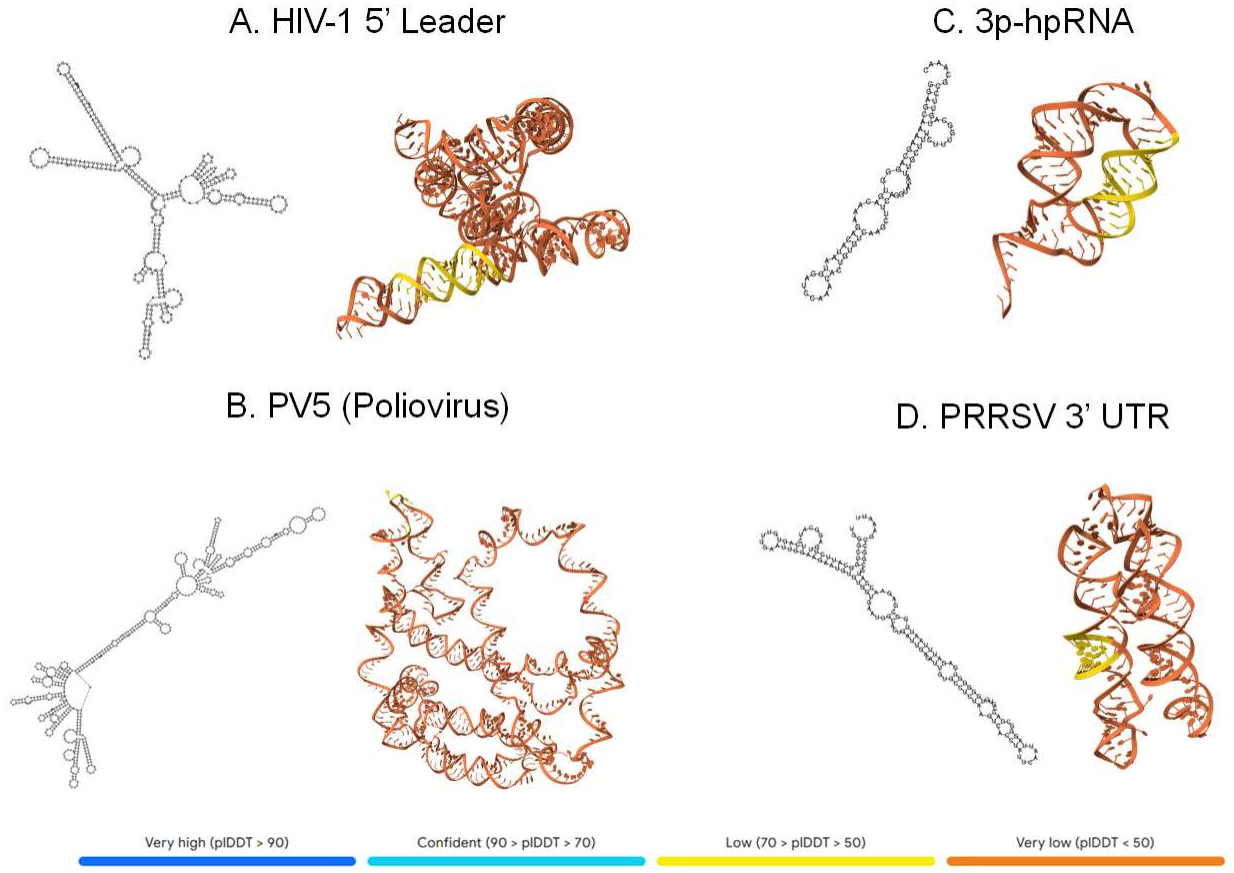
Secondary and tertiary structure predictions for the indicated RNA. Secondary predictions were performed using ViennaFold. Tertiary predictions were performed by AlphaFold3. Color indicates structure confidence (predicted Local Distance Difference Test).

**Supplemental Figure 4.**
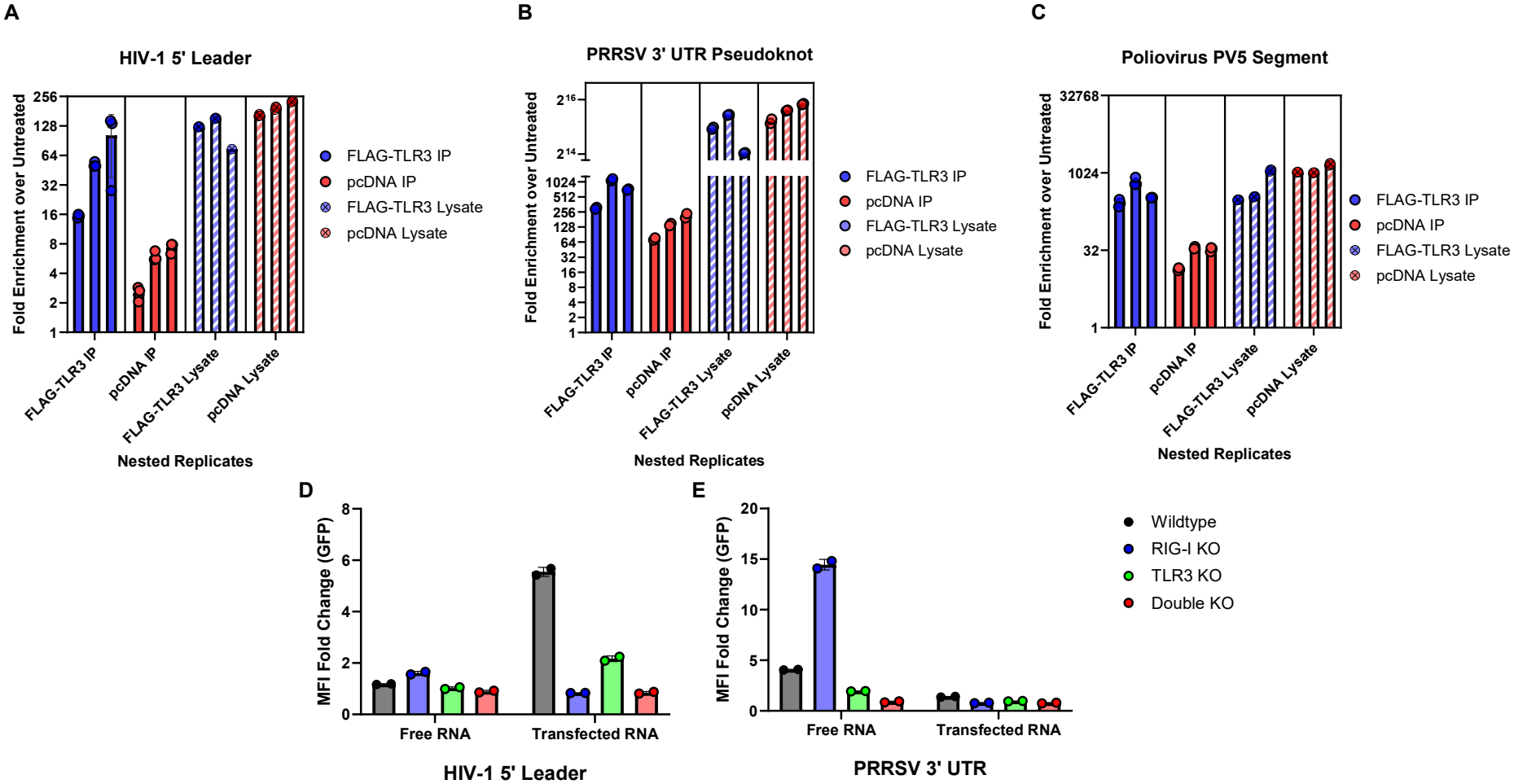
A-C) Relative RNA recovery of the HIV-1 5’ leader (A), PRRSV 3’ UTR pseudoknot (B), and poliovirus PV5 segment (C) as measured by the difference in qPCR Ct values over untreated controls. IP samples represent the recovery after immunoprecipitation while lysate samples represent recovery of input RNA from the fraction of cells split before fixation. (D, E) NF-κB activation assays for the HIV-1 5’ leader sequence and the PRRSV 3’ UTR pseudoknot. Free RNA was 2.5 μg/ml (HIV-1) or 10 μg/ml (PRRSV) and transfected RNA was 2 μg/ml.

**Supplemental Figure 5.**
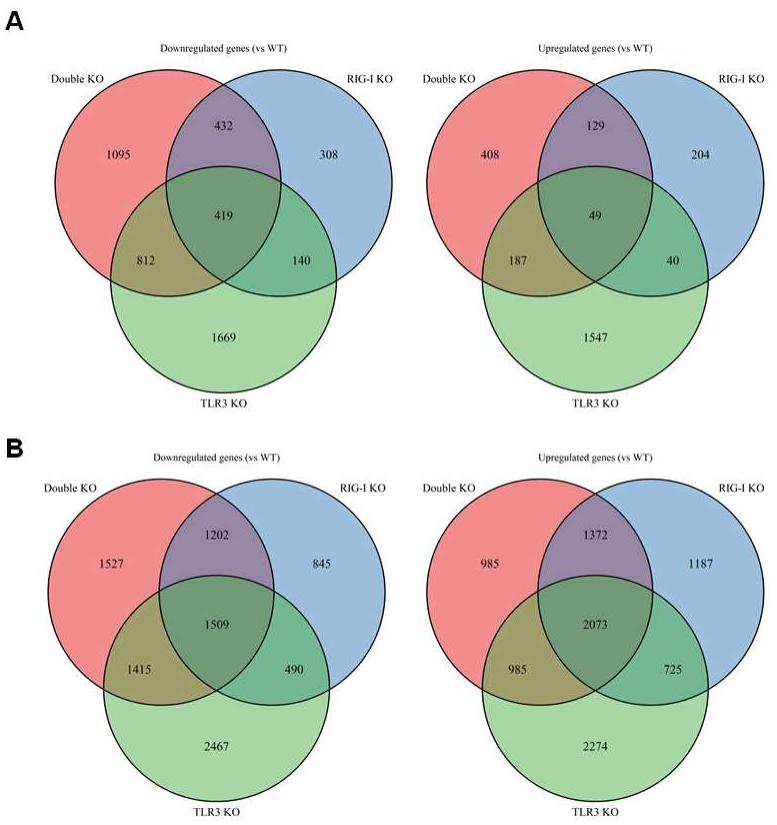
Venn diagrams of differentially expressed genes, relative to the wildtype reporter, with overlapping directionality between each knockout reporter. A cutoff of FDR < 0.05 and log2foldchange > 0.585 (1.5 fold) (A) or FDR < 0.05 and no log2foldchange cutoff (B).

**Supplemental Figure 6.**
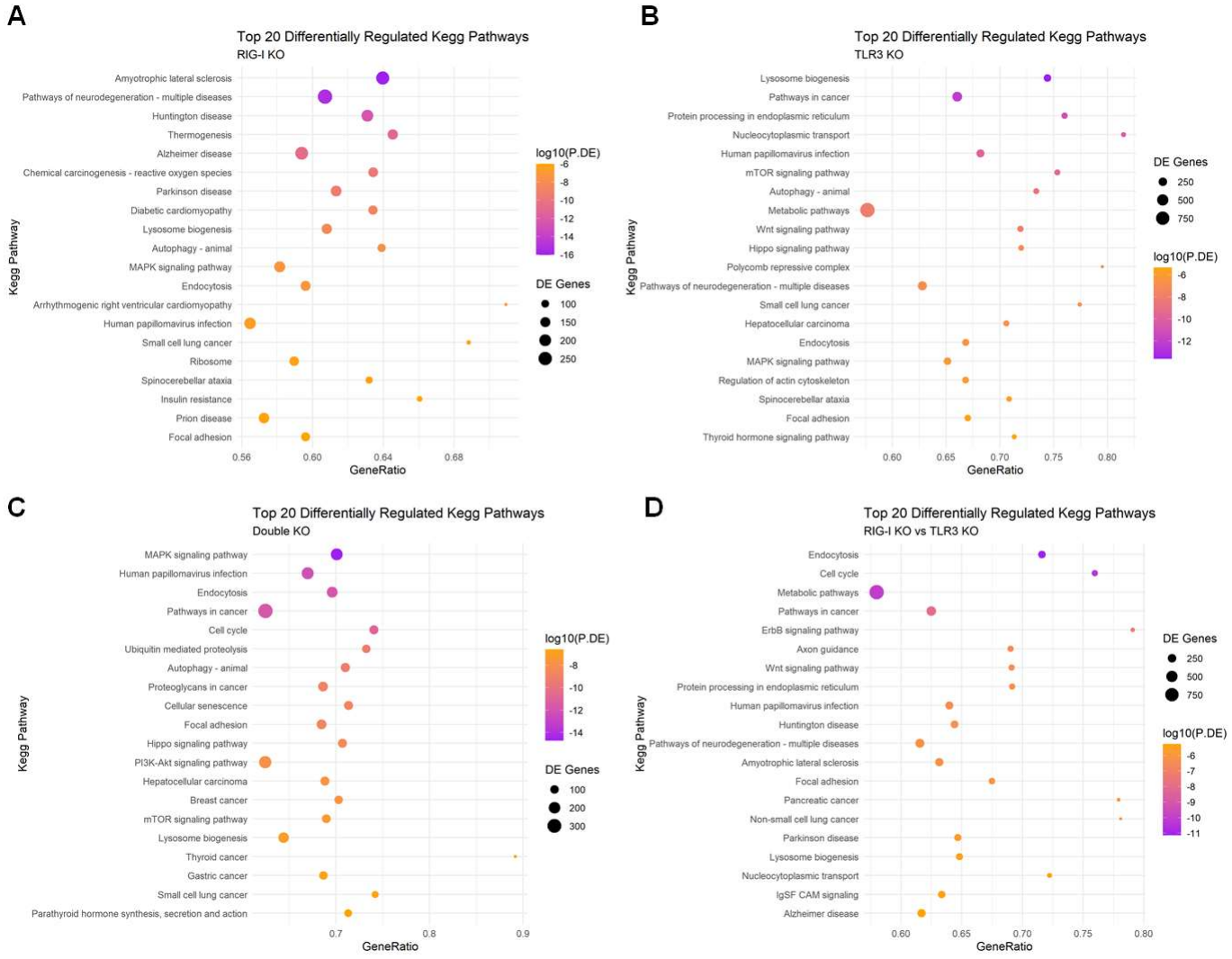
KEGG pathways over-represented in the differentially expressed genes between the wildtype reporter and A) the RIG-I KO, B) the TLR3 KO, C) the double KO, or directly between the RIG-I KO and the TLR3 KO (D) when analyzed with any fold change and a cutoff of FDR < 0.05.

**Supplementary Table 1.**
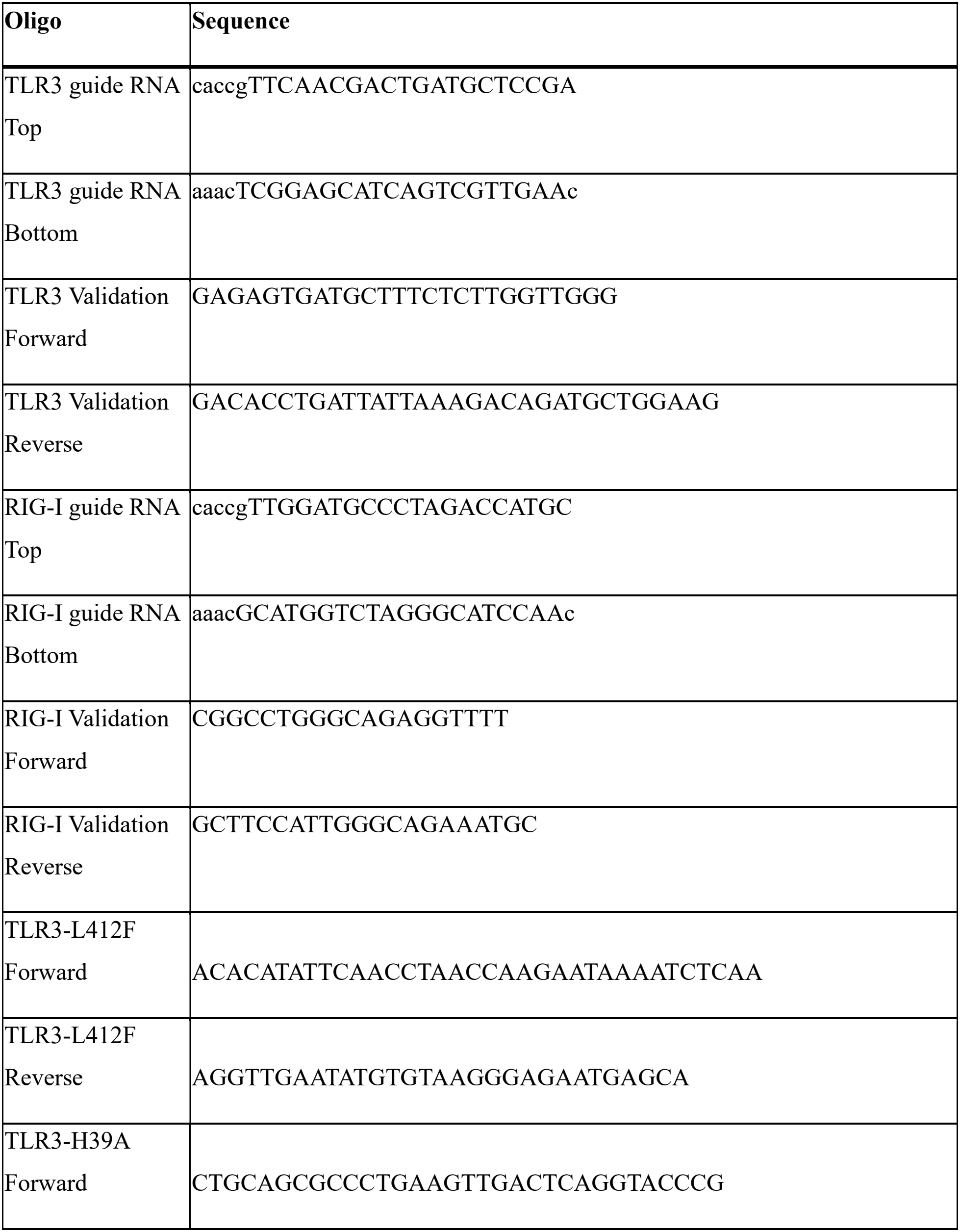
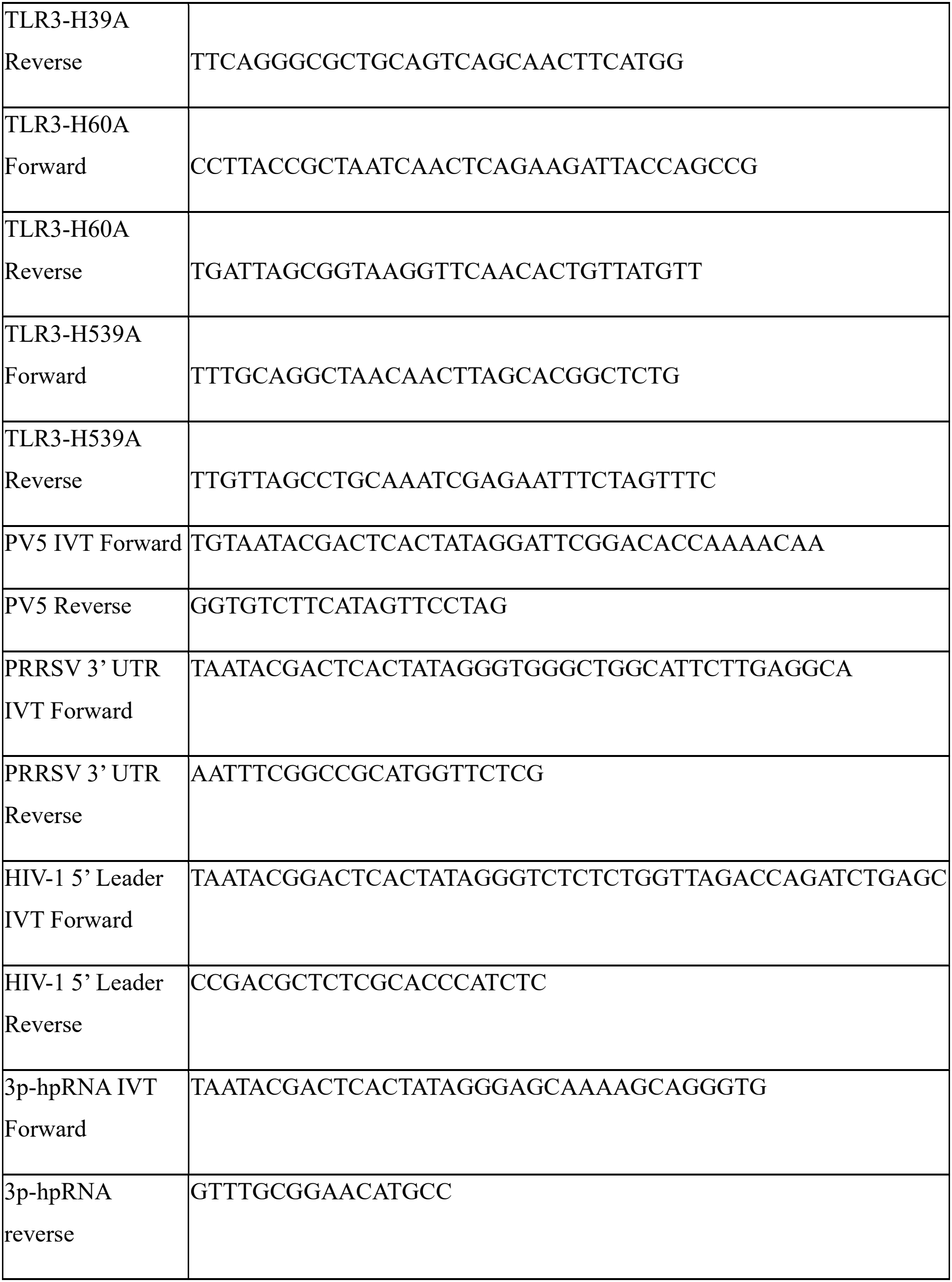
Oligonucleotide and Primer Sequences.

**Supplementary Table 2.**
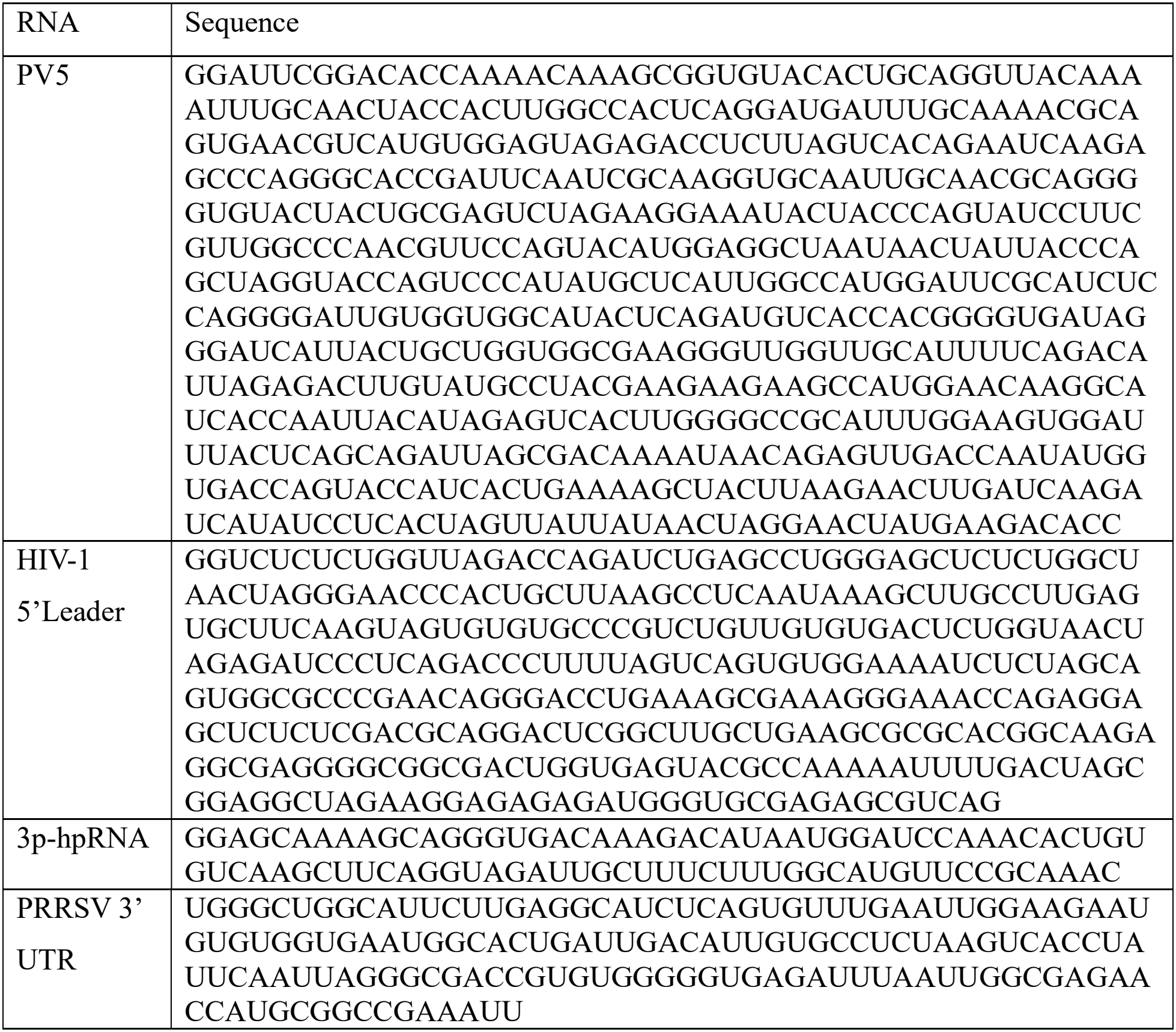
RNA sequences.

